# AnatoCoRe: A Geometry-Aware Framework for Cell-Population Correspondence and Gene Repositioning Across Tissue States

**DOI:** 10.64898/2026.11.27.769742

**Authors:** Shuying Han, Rong Ma

## Abstract

Spatial transcriptomics enables the characterization of cellular organization and gene expression within intact tissues, but comparing spatial patterns across disease states remains challenging when tissue morphology and cellular composition change. In particular, changes in the spatial distribution of gene expression may reflect either the redistribution of cell populations or alterations in gene localization within those populations. Here, we introduce AnatoCoRe, a geometry-aware, alignment-free framework for disentangling these complementary aspects of tissue remodeling. Using tissue-intrinsic coordinates, we develop a layer-aware distributional similarity measure to identify anatomically corresponding cell populations without requiring cell-to-cell matching or conserved transcriptional profiles. In a mouse colitis MERFISH atlas, AnatoCoRe recovered previously reported relationships between fibroblast populations in healthy and inflamed tissues among the top three candidates in 91% of comparisons, compared with 52– 72% for four existing spatial integration methods. Application to an independent skin-inflammation atlas further demonstrated its ability to characterize anatomical correspondence during inflammatory remodeling. At the gene level, we develop two complementary statistics that quantify directional displacement and changes in the spatial dispersion of gene expression relative to the host cell population, together with a meta-analytic framework for cross-condition inference. Simulations demonstrated approximately nominal Type I error for both statistics, while targeted benchmarks showed their ability to prioritize directional displacement and dispersion changes in the presence of competing spatial signals. Comparisons with existing spatial-expression methods further demonstrated that AnatoCoRe captures biologically relevant patterns of gene repositioning that are less readily identified by conventional approaches. In the colitis atlas, we identified 126 significant changes in directional displacement and 31 in relative dispersion among 892 gene–population correspondence–layer comparisons, revealing spatial reorganization of signaling and matrix-remodeling genes within fibroblast populations. Our framework provides complementary measures of cellular and molecular spatial reorganization across remodeled tissues without requiring cross-section alignment.

## 1 Introduction

Spatial transcriptomics enables the characterization of cellular organization and gene expression within intact tissues, providing new opportunities to investigate how tissue architecture changes across physiological and disease states [1, 2]. Anatomical position is closely associated with cellular identity and function, as distinct cell populations occupy specialized tissue compartments and cells within the same lineage can exhibit position-dependent transcriptional programs [3, 4]. During tissue injury and inflammation, changes in cellular composition and transcriptional states can be accompanied by substantial spatial reorganization [2, 5, 6]. Understanding these changes requires comparing the anatomical distributions of cells and gene expression across tissue states. However, differences in tissue morphology and cellular organization complicate such comparisons, particularly when corresponding anatomical regions cannot be directly matched between sections.

One important question is whether cell populations occupy corresponding anatomical niches despite changes in their transcriptional profiles. During inflammation, resident cell populations can acquire distinct disease-associated states while retaining recognizable relationships with anatomical compartments. For example, studies of intestinal inflammation, lung injury, and diseased skin have identified spatially organized fibroblast populations associated with tissue remodeling [2, 4, 7, 8]. Existing computational approaches facilitate cross-sample integration by aligning tissue sections or inferring correspondences between spatial observations. PASTE2 uses optimal transport to align sections while accommodating partial overlap [9], STalign estimates nonlinear transformations through diffeomorphic registration [10], and SLAT integrates molecular and spatial information to identify cell-level correspondences across samples [11]. These approaches provide valuable tools for relating spatial observations across sections. However, identifying populations that occupy similar anatomical locations is a different objective from aligning individual cells or estimating transformations between tissue sections. A direct comparison of population-level positional distributions may therefore provide information about anatomical correspondence that is not captured by transcriptional similarity.

A related problem arises when interpreting changes in spatial gene expression. Spatially organized transcriptional programs contribute to physiological specialization, and tissue injury can alter the localization of inflammatory and regenerative gene expression [3, 5, 6]. However, a gene may appear at a different anatomical location simply because the population expressing it has redistributed. For instance, if fibroblasts shift toward a deeper region of an inflamed tissue, transcripts associated with those cells may exhibit a similar shift without changing their localization relative to the fibroblast population. Gene expression may also become more concentrated or dispersed within a population without a corresponding change in its mean position. These patterns have different biological interpretations, yet they can all produce changes in the spatial distribution of expression. Existing spatial-expression methods identify genes with differential spatial-expression patterns across conditions [12, 13]. However, detecting changes in spatial expression does not necessarily distinguish the underlying patterns of gene repositioning. In particular, directional displacement and changes in spatial dispersion represent distinct aspects of gene localization that may have different biological interpretations. Quantifying the direction and magnitude of these changes relative to the expressing cell population provides a more specific characterization of molecular spatial reorganization.

Here, we introduce AnatoCoRe, a geometry-aware, alignment-free statistical framework for comparing cellular and molecular spatial organization across tissue states. Our approach represents cell positions using anatomical layers and normalized within-layer coordinates constructed independently for each section [14], enabling comparisons of spatial distributions without estimating pairwise transformations or matching individual cells. At the population level, we develop a layer-aware similarity measure that integrates within-layer positional distributions and population occupancy across anatomical compartments to identify candidate correspondences. At the gene level, rather than solely testing for differences in spatial expression, we introduce two population-relative statistics that quantify distinct aspects of gene localization. Directional displacement *δ* measures shifts in transcript-weighted mean position relative to the host population, whereas rank-based dispersion *V* characterizes changes in the spatial concentration or spread of expression. These statistics provide anatomically interpretable measures of localization change that complement regression-based and other differential spatial-expression methods. By combining section-level estimates through random-effects meta-analysis, AnatoCoRe supports cross-condition inference while accounting for between-section heterogeneity.

We evaluate AnatoCoRe through extensive simulations, comparative benchmarking against existing spatial integration and gene-expression analysis methods, and systematic analyses of multiplexed error-robust fluorescence in situ hybridization (MERFISH) datasets from mouse models of intestinal and skin inflammation [2, 8]. At the population level, we demonstrate that anatomical positional similarity recovers biologically supported fibroblast correspondences despite disease-associated transcriptional remodeling. At the gene level, simulations assess the statistical properties of *δ* and *V* and their ability to prioritize directional displacement and dispersion changes in the presence of competing spatial signals. Comparisons with negative-binomial regression baselines and published methods further illustrate the complementary utility of the proposed statistics in characterizing gene repositioning. Our analysis of intestinal inflammation reveals spatially polarized transcriptional remodeling within crypt-associated fibroblasts, including changes in the localization of genes involved in epithelial regeneration and Wnt signaling. Analysis of inflammatory skin further reveals changes in fibroblast anatomical correspondence and distinct patterns of population-relative gene localization. Together, these results demonstrate the utility of AnatoCoRe in revealing spatial aspects of tissue remodeling beyond changes in cellular composition and gene expression abundance. The software implementation of AnatoCoRe is publicly available at https://github.com/ShuyingHan410/tissue-intrinsic-repositioning.

## 2 Results

### 2.1 Overview of AnatoCoRe

Tissue remodeling can alter both the anatomical organization of cell populations and the spatial distribution of gene expression. However, changes in gene localization may arise from redistribution of the expressing cell populations rather than changes in expression localization within those populations. Distinguishing these processes across tissue states is particularly challenging when tissue sections differ in morphology and cellular composition. To address this problem, we developed an alignment-free statistical framework that uses anatomical geometry as a common reference for comparing cell-population distributions and quantifying gene repositioning relative to those populations (Figure 1).

**Figure 1:**
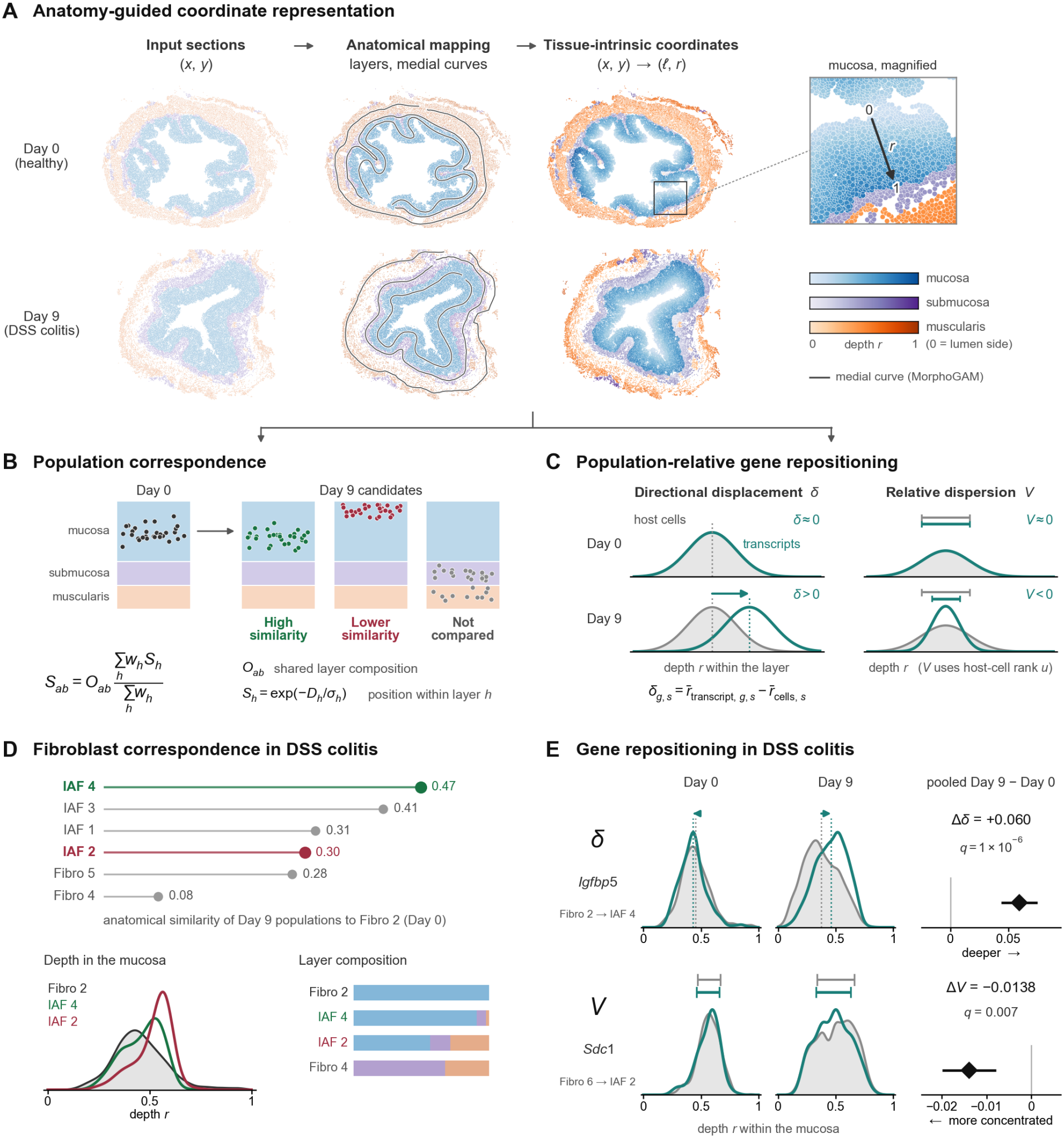
Overview of the AnatoCoRe framework for comparing spatial transcriptomic data across tissue states. **(A)** Representative healthy (Day 0) and DSS-colitis (Day 9) mouse colon MERFISH sections are independently mapped to anatomical layers and normalized within-layer depth using MorphoGAM. **(B)** Cell-population correspondence combines within-layer positional similarity and anatomical layer occupancy to identify populations occupying corresponding anatomical niches across conditions. **(C)** Directional displacement *δ* measures transcript-weighted mean position relative to the host-cell population, whereas rank-based dispersion *V* quantifies the relative concentration or spread of gene expression. **(D)** Anatomical similarity rankings, mucosal depth distributions and layer compositions illustrate the correspondence between Fibro 2 and IAF 4. **(E)** Representative distributions of *Igfbp5* and *Sdc1* illustrate directional displacement and changes in relative dispersion, respectively. Section-level estimates are pooled within each condition using random-effects meta-analysis, and the resulting estimates are contrasted between conditions to quantify changes in population-relative gene localization.

AnatoCoRe begins by representing cells in tissue-intrinsic coordinates defined by their anatomical layer and normalized within-layer position (Figure 1A). These coordinates are constructed independently for each section using MorphoGAM [14], allowing spatial distributions to be compared across sections with different geometries without requiring pairwise registration. Building on this representation, we define a layer-aware distributional similarity measure to identify cell populations occupying corresponding anatomical niches across conditions (Figure 1B,D). Positional distributions are compared within corresponding layers using Jensen–Shannon divergence, and the resulting similarities are integrated with information on population occupancy across layers. Aggregating these comparisons across section pairs produces rankings of candidate population correspondences based on anatomical localization rather than transcriptional similarity or individual cell matching.

Having established a common anatomical reference, we next ask whether gene expression changes its localization relative to the spatial distribution of the host population (Figure 1C,E). We define a directional displacement statistic, *δ*, as the difference between the transcript-weighted mean position of a gene and the mean position of its host cells. Comparing *δ* across conditions distinguishes changes in relative gene localization from shifts attributable solely to population redistribution. To characterize changes that may occur without directional displacement, we additionally consider a rank-based dispersion statistic, *V*, which quantifies the spatial spread of gene expression relative to the host population. Section-level estimates are combined using random-effects meta-analysis, allowing cross-condition comparisons while accounting for sampling uncertainty and between-section heterogeneity. This formulation provides complementary measures of cellular anatomical correspondence and molecular spatial reorganization across tissue states.

### 2.2 Tissue-intrinsic positional similarity reveals biologically supported fibroblast correspondences

A central objective of AnatoCoRe is to identify anatomically corresponding cell populations across tissue states without spatial registration. To evaluate whether tissue-intrinsic positional similarity captures biologically meaningful population relationships, we applied AnatoCoRe to a MERFISH atlas of dextran sulfate sodium (DSS)-induced colitis in mice [2]. The dataset comprises 10 healthy (Day 0) and 21 inflamed (Day 9) colon sections, yielding 210 possible cross-condition section pairs. The original atlas identified distinct inflammation-associated fibroblast (IAF) populations and proposed their healthy fibroblast origins based on gene-expression signatures, anatomical localization, and supporting evidence from abundance changes and lineage tracing. We evaluated three atlas-supported reference correspondences, including Fibroblast (Fibro) 2 to IAF 4 in the upper crypt region, Fibro 6 to IAF 2/IAF 3 near the crypt base, and Fibro 7 to Fibro 4 in the submucosa. A correspondence was considered evaluable when the source and target populations each contained at least 30 cells in their respective sections, yielding 180, 200, and 210 eligible section pairs.

The pooled anatomical similarity matrix prioritized several atlas-supported fibroblast correspondences (Figure 2A). For Fibro 2, IAF 4 was the highest-scoring alternative to the same-label Fibro 2 population (0.47 versus 0.49), followed by IAF 3 (0.41). Fibro 4 was the highest-scoring Day 9 candidate for Fibro 7 (0.41). In contrast, the correspondence between Fibro 6 and IAF 2/IAF 3 was less distinct, with similarity scores of 0.35 and 0.32, compared with 0.42 for same-label Fibro 6 and approximately 0.35 for IAF 1. Several populations also exhibited strong similarity to their same-label counterparts across conditions, as expected for populations that retain their anatomical position through inflammation, which serves as an internal positive control for the score. Representative sections illustrate how these scores reflect differences in anatomical localization (Figure 2B,C). Fibro 2 in healthy tissue and IAF 4 in inflamed tissue occupied similar positions within the mucosa, with median normalized positions of *r* = 0.44 and *r* = 0.47. By comparison, the non-matching Day 9 population Fibro 6 was positioned farther toward the crypt base (*r* = 0.60). Thus, the similarity score captures correspondence in population-specific anatomical distributions without requiring individual cell matching.

**Figure 2:**
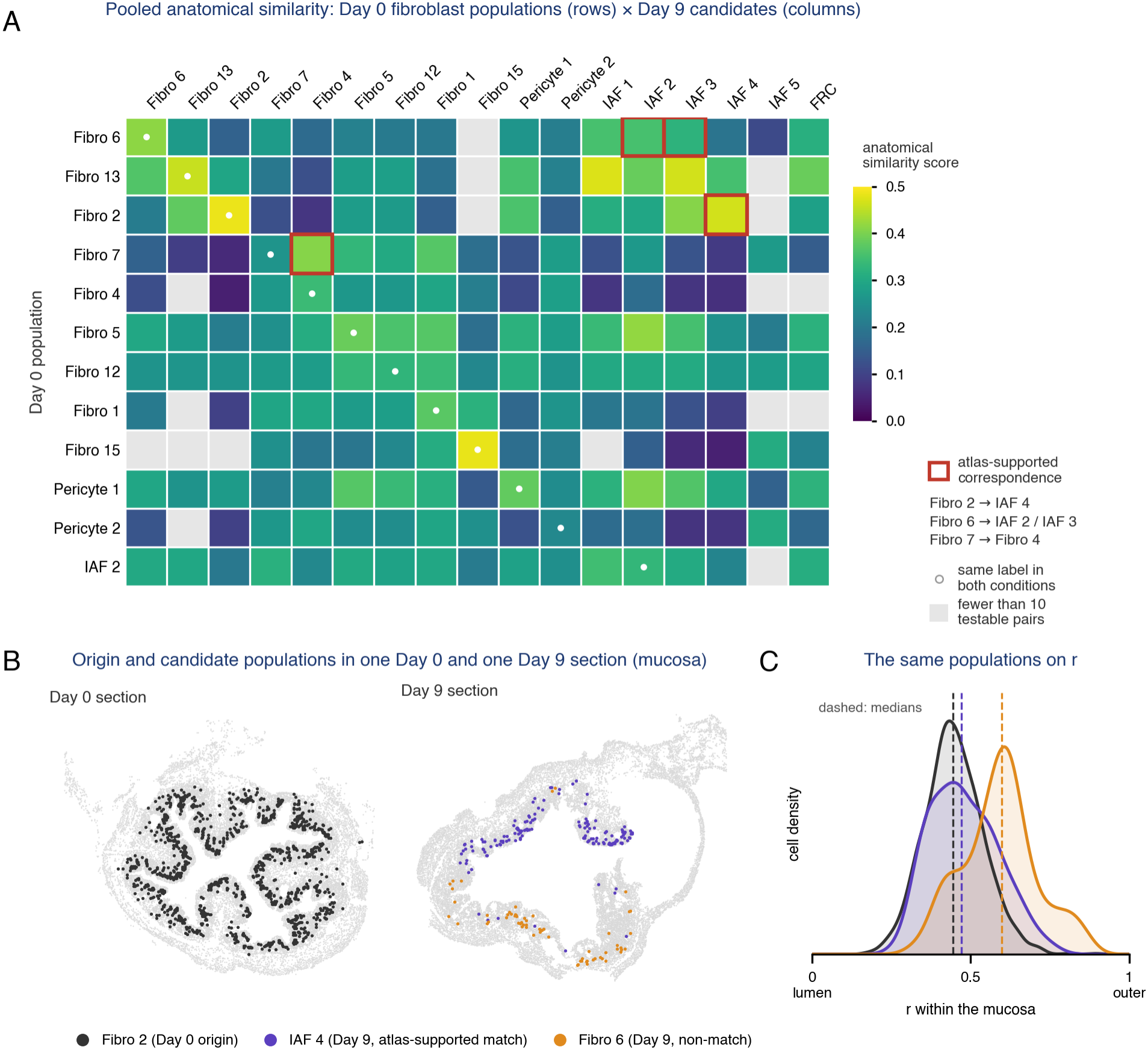
Anatomical similarity and fibroblast population correspondence in DSS colitis. **(A)** Pooled anatomical similarity between Day 0 fibroblast populations and candidate Day 9 populations. Red outlines indicate atlas-supported correspondences, whereas white dots indicate populations with matching annotations across conditions. **(B)** Representative spatial distributions of Fibro 2 in healthy tissue and IAF 4 and Fibro 6 in inflamed tissue. **(C)** Normalized mucosal depth distributions of the corresponding populations, illustrating the anatomical similarity between Fibro 2 and IAF 4.

### 2.3 AnatoCoRe improves the recovery of cell population correspondences over existing spatial integration methods

We next benchmarked AnatoCoRe against four established spatial comparison methods, moscot [15], PASTE2 [9], SLAT [11], and STalign [10], using the same Day 0–Day 9 section pairs (Figure 3A,B). For each method, candidate Day 9 populations were ranked by their inferred correspondence to a Day 0 population. Performance was evaluated using the normalized rank of the atlas-supported target, with zero indicating the highest-ranked candidate.

**Figure 3:**
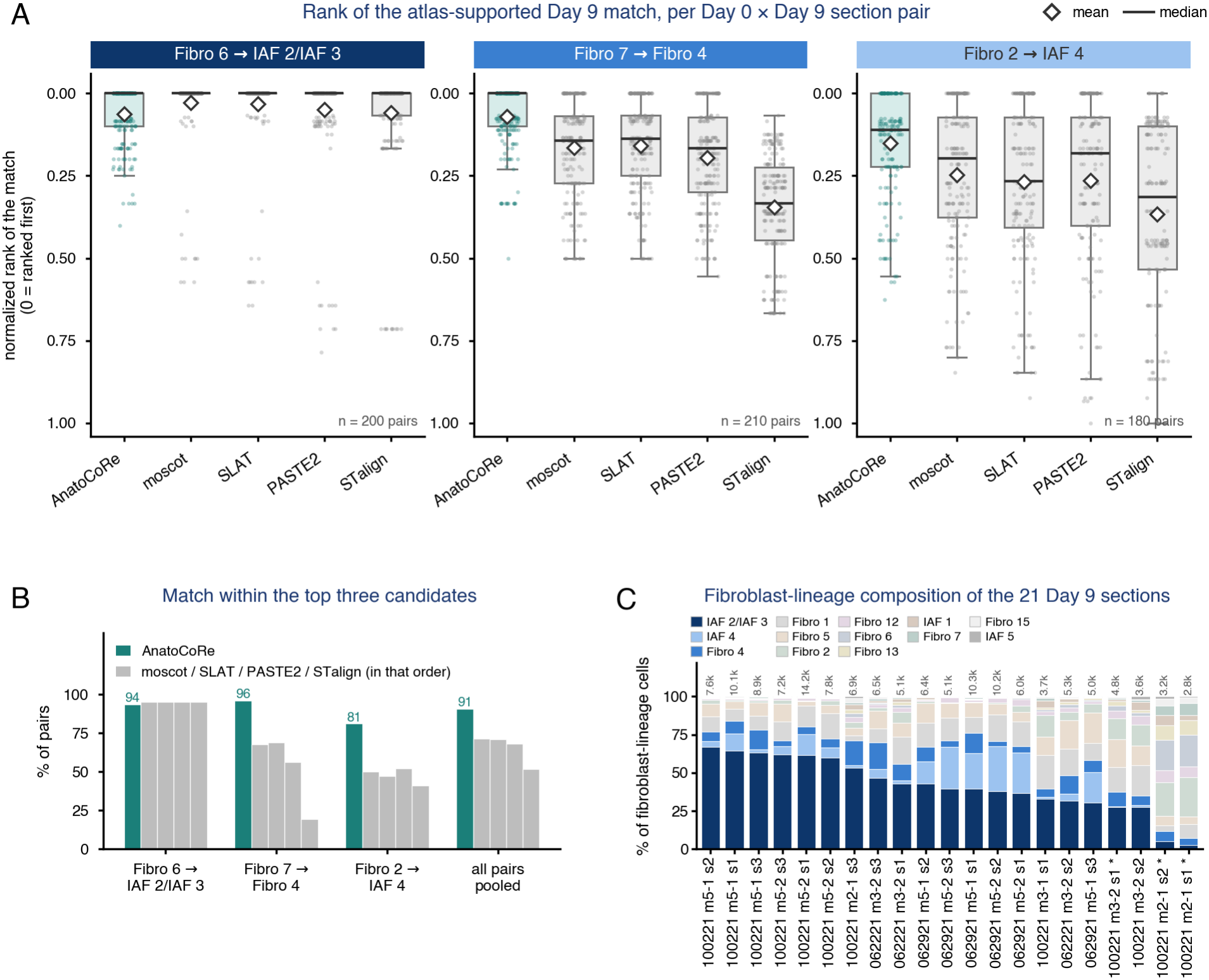
Benchmarking fibroblast population correspondence across spatial comparison methods. **(A)** Normalized ranks of atlas-supported Day 9 population correspondences across Day 0–Day 9 section pairs for AnatoCoRe, moscot, SLAT, PASTE2 and STalign. The three reference relationships are Fibro 6–IAF 2/IAF 3, Fibro 7–Fibro 4 and Fibro 2–IAF 4, with 200, 210 and 180 eligible section pairs, respectively. A normalized rank of 0 indicates the highest-ranked candidate, with lower values indicating better recovery. Points represent individual section pairs, boxes indicate the median and interquartile range, and diamonds indicate means. **(B)** Percentage of eligible section-pair comparisons in which an atlas-supported target ranked among the top three Day 9 candidates, shown separately for each reference relationship and pooled across relationships. **(C)** Relative abundance of fibroblast-lineage populations across the 21 Day 9 sections. Stacked bars indicate the proportions of cells annotated as IAF 2/IAF 3, IAF 4, Fibro 4 or other fibroblast-lineage populations. The total number of fibroblast-lineage cells is shown above each bar. Asterisks indicate sections in which IAF 4 did not meet the minimum cell-count requirement for correspondence evaluation.

Across the three reference relationships, AnatoCoRe recovered an atlas-supported target among the top three candidates in 91% of eligible comparisons, compared with 52–72% for the comparison methods (STalign, 52%; PASTE2, 68%; SLAT, 71%; moscot, 72%). AnatoCoRe also achieved a lower mean normalized rank (0.09 versus 0.14–0.25). For Fibro 2–IAF 4 and Fibro 7–Fibro 4, AnatoCoRe achieved top-three recovery rates of 81% and 96%, compared with 41–52% and 20–69% for the comparison methods. In contrast, all methods achieved high recovery for Fibro 6–IAF 2/IAF 3, with the comparison methods showing slightly higher top-three recovery (95% versus 94%). These results indicate that correspondence recovery varied across fibroblast populations, with AnatoCoRe showing the largest improvements for relationships less consistently recovered by the comparison methods.

To investigate whether candidate population abundance contributed to these differences, particularly the strong recovery of Fibro 6–IAF 2/IAF 3 by the comparison methods, we examined fibroblast composition across the 21 Day 9 sections (Figure 3C). IAF 2 and IAF 3 together accounted for 3–67% of fibroblast-lineage cells, compared with 0–29% for IAF 4 and 3–18% for Fibro 4. Within each Day 0 source population and section pair, candidate abundance was strongly associated with the aggregated correspondence scores of the comparison methods (median Spearman’s *ρ* = 0.83–1.00), whereas AnatoCoRe’s positional similarity showed a weaker association (*ρ* = 0.13). Consistent with this pattern, STalign ranked IAF 2/IAF 3 first in approximately two-thirds of section pairs across multiple Day 0 populations, including Fibro 4 and Fibro 7. Similarly, moscot, SLAT and PASTE2 frequently prioritized IAF 2/IAF 3 for Fibro 6 (74–87%), but also for Fibro 2 (55%). In contrast, AnatoCoRe ranked these candidates first for Fibro 6 in 56% of pairs, but rarely for Fibro 7 (1%) or Fibro 4 (0%). These findings suggest that the abundance of IAF 2/IAF 3 may contribute to their frequent prioritization by the comparison methods, supporting recovery of Fibro 6–IAF 2/IAF 3 while potentially reducing sensitivity to less abundant corresponding populations.

### 2.4 Population-relative statistics prioritize distinct patterns of spatial gene repositioning

Having evaluated cell-population correspondence, we next assessed whether our gene-level statistics from AnatoCoRe could distinguish their targeted spatial changes from other forms of expression variation. We designed simulations using the anatomical coordinates of Day 0 Fibro 2 cells in the mucosa, generating 100 genes across ten sections per condition (Figure 4A). In the first setting, one target gene exhibited directional displacement (Δ*δ* = 0.05), while the remaining 99 genes exhibited changes in dispersion or expression shape. In the second setting, the target exhibited altered dispersion (Δ*V* = 0.01), with non-target genes exhibiting directional or shape changes. We varied the strength of competing spatial signals across three levels and generated 200 datasets per setting. As each method produced a ranking of the 100 genes, we used the rank of the target to assess performance. We compared our statistics with three in-house negative-binomial regression baselines (NB-linear, NB-quadratic and NB-spline), MorphoGAM, DESpace2 and River [12–14].

**Figure 4:**
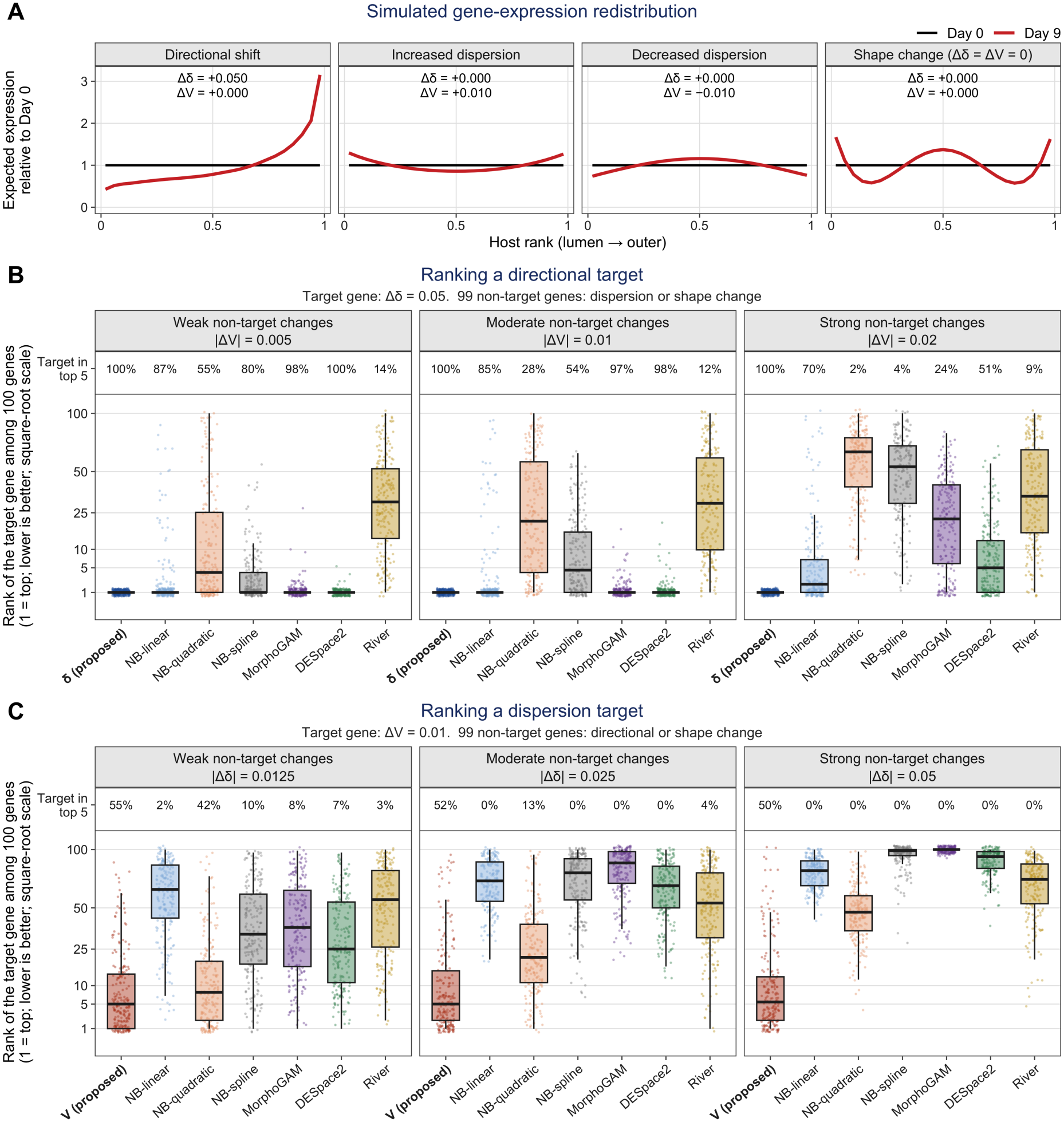
Targeted ranking of genes exhibiting directional displacement and dispersion changes. **(A)** Simulated gene-expression patterns illustrating directional displacement (Δ*δ* = 0.05), increased or decreased dispersion (Δ*V* = *±*0.01), and changes in expression shape that preserve both statistics. Curves show expected expression along host-cell rank at Day 0 (black) and Day 9 (red). **(B)** Ranking of a gene exhibiting directional displacement among 99 non-target genes with dispersion or shape changes of increasing strength. **(C)** Corresponding analysis for a gene exhibiting altered dispersion among non-target genes with directional or shape changes. Each setting includes 200 simulated datasets with ten sections per condition. Points represent individual datasets, boxes indicate the median and interquartile range, and percentages give the proportion of datasets in which the target ranked among the top five genes. Lower ranks indicate higher prioritization. The comparison includes three in-house negative-binomial regression baselines (NB-linear, NB-quadratic and NB-spline), MorphoGAM, DESpace2 and River. Gene rankings were based on absolute contrasts for *δ, V*, NB-linear and NB-quadratic; *p*-values for NB-spline and DESpace2; differences between fitted condition-specific depth smooths for MorphoGAM; and Borda scores averaged across five training seeds for River. The proposed statistics were evaluated against targets defined by their respective spatial moments, so the simulations assess target-specific prioritization rather than general detection of spatial-expression changes.

When the target exhibited directional displacement, *δ* ranked it first in more than 99% of simulated datasets at every strength of competing spatial changes (Figure 4B). NB-linear, MorphoGAM and DESpace2 performed similarly when competing signals were weak or moderate, but their rankings deteriorated as non-target dispersion and shape changes became stronger. Under the strongest setting, their top-five recovery rates declined to 70%, 24% and 51%, while *δ* continued to rank the target first.

For dispersion changes, *V* maintained a median target rank of five, with top-five recovery rates of approximately 50–55% across competing signal strengths (Figure 4C). The rankings from NB-spline, MorphoGAM and DESpace2 deteriorated as competing directional and shape changes became stronger. NB-quadratic showed greater sensitivity to dispersion than these methods, although *V* ranked the target higher in 72% of datasets.

Additional simulations demonstrated approximately nominal Type I error for both *δ* (4.7–5.1%) and *V* (4.2–5.9%), with controlled false discovery rates under multiple-testing correction (Supplementary Figures S1 and S2). We further examined statistical power, confidence interval coverage, and robustness to changes in population localization and transcript abundance, with detailed results provided in the Supplementary Information.

We next examined whether these differences were reflected in experimental data by comparing gene rankings across 878 comparisons retained for cross-method ranking from eight correspondence-by-layer families in the DSS colitis MERFISH atlas. For example, *Igfbp5* in the Fibro 2 → IAF 4 correspondence exhibited a positive displacement contrast (Δ*δ* = +0.060, *q* = 1 *×* 10^−6^) and was ranked first by both *δ* and NB-linear, with similarly high rankings under MorphoGAM and DESpace2 (Figure 5A). Other genes, including *Wnt5a, Fgf7, Pfkfb3* and *Grem1*, provided additional examples of directional changes in expression localization relative to their host populations. Several of these genes are associated with anatomically distinct fibroblast populations, including *Wnt5a*-expressing crypt-tip fibroblasts and *Igfbp5*- and *Grem1*-expressing crypt-base-associated fibroblasts [2].

**Figure 5:**
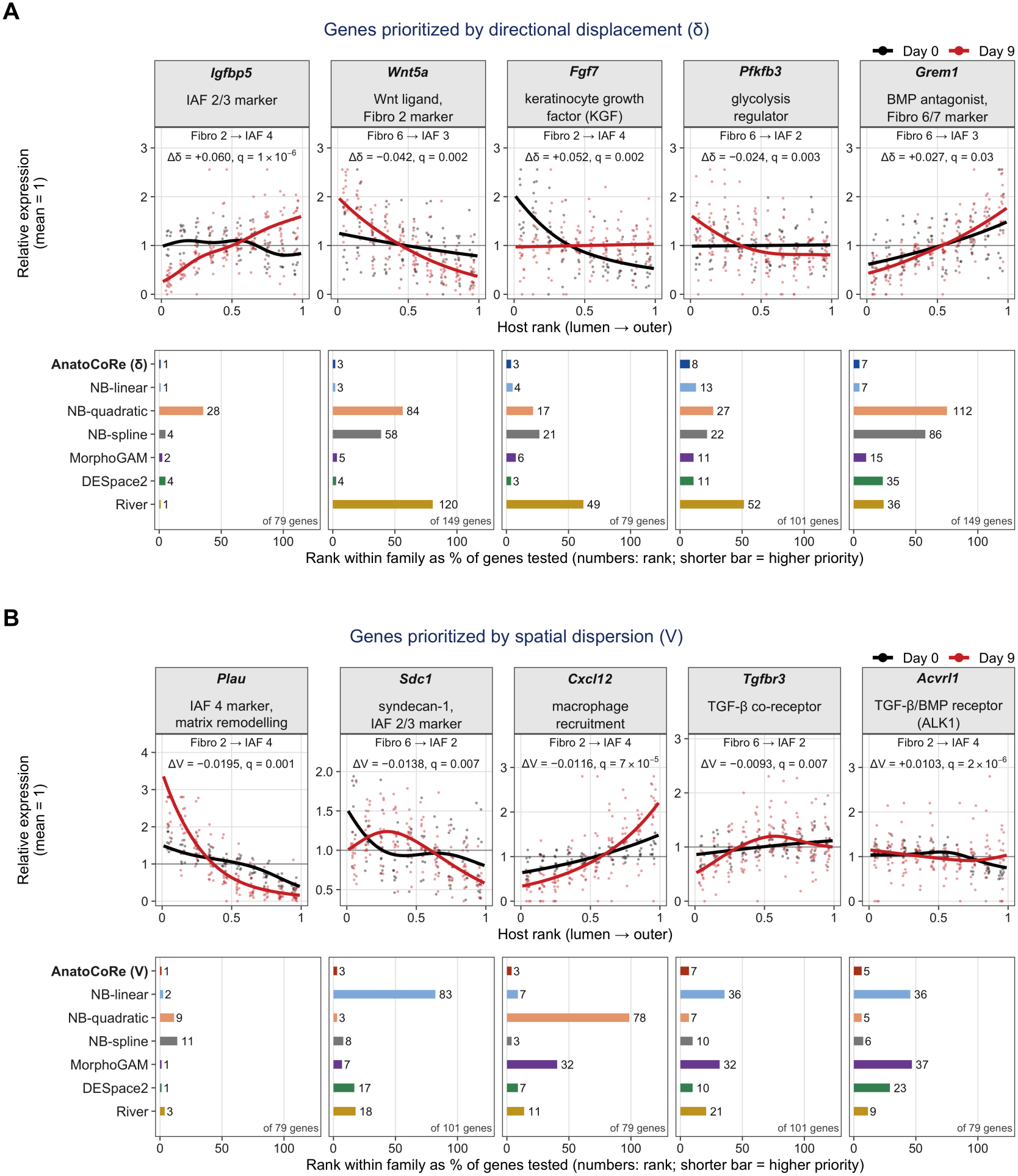
Genes prioritized by directional displacement and relative dispersion in DSS colitis. **(A)** Representative genes prioritized by the directional displacement statistic *δ*. **(B)** Representative genes prioritized by the relative dispersion statistic *V* . Upper panels show spatial expression profiles within the indicated fibroblast populations at Day 0 (black) and Day 9 (red), plotted against host-cell rank from the lumen-facing to the outer side of the mucosa. Points show the average transcript count per cell within each positional decile of a tissue section, divided by the mean transcript count across all host cells in that section. Curves are condition-specific negative-binomial smooths fitted with total cellular transcript counts as an offset and normalized to unit mean. The pooled cross-condition contrast and adjusted *q*-value are shown for each gene. Lower panels compare gene rankings across the proposed statistics, three in-house negative-binomial regression baselines, MorphoGAM, DESpace2 and River. Numbers indicate ranks within each correspondence-by-layer family, while bars show ranks normalized by the number of genes tested, with shorter bars indicating higher prioritization.

Greater differences emerged for genes prioritized by *V* . Among the ten highest-ranked genes within each family, the quadratic regression baseline showed the strongest agreement with *V* among the comparison methods, whereas DESpace2 and MorphoGAM assigned substantially lower rankings to several genes exhibiting changes in relative spatial spread. Examples included *Plau, Sdc1, Cxcl12, Tgfbr3* and *Acvrl1* (Figure 5B). In particular, *Plau*, a previously identified marker of inflammation-associated IAF 4 fibroblasts [2], exhibited increased spatial concentration (Δ*V* = − 0.0195, *q* = 0.001), whereas *Acvrl1* showed increased relative dispersion (Δ*V* = +0.0103, *q* = 2 *×* 10^−6^). These examples illustrate how *V* characterizes changes in spatial concentration or spread that are not fully described by directional displacement.

These analyses show that *δ* and *V* provide complementary measures of directional displacement and relative dispersion that may not be prioritized by methods designed to detect broader spatial-expression differences. Because the simulated targets were defined by the spatial moments measured by the proposed statistics, the benchmarking results establish their target-specific performance rather than general superiority over existing methods. The real-data comparisons further illustrate how these measures can characterize distinct patterns of molecular repositioning across inflammatory tissue states.

### 2.5 Gene repositioning reveals spatially polarized remodeling of crypt-associated fibroblasts during intestinal inflammation

We next applied the gene-level statistics to the fibroblast correspondences identified in the DSS-colitis MERFISH atlas to characterize changes in gene-expression localization during inflammation [2]. Significant directional displacement was concentrated in the mucosa, particularly among correspondences involving inflammation-associated fibroblasts, with most changes oriented toward the crypt base (Figure 6A,B). These changes reflected the emergence, loss, reversal, and modulation of existing positional preferences (Supplementary Figure S3). Changes in relative dispersion were less frequent and included both increased concentration and spread of expression. Although some genes exhibited significant changes in both statistics, others were identified by only one, suggesting that directional displacement and relative dispersion characterize complementary aspects of spatial remodeling (Figure 6C).

**Figure 6:**
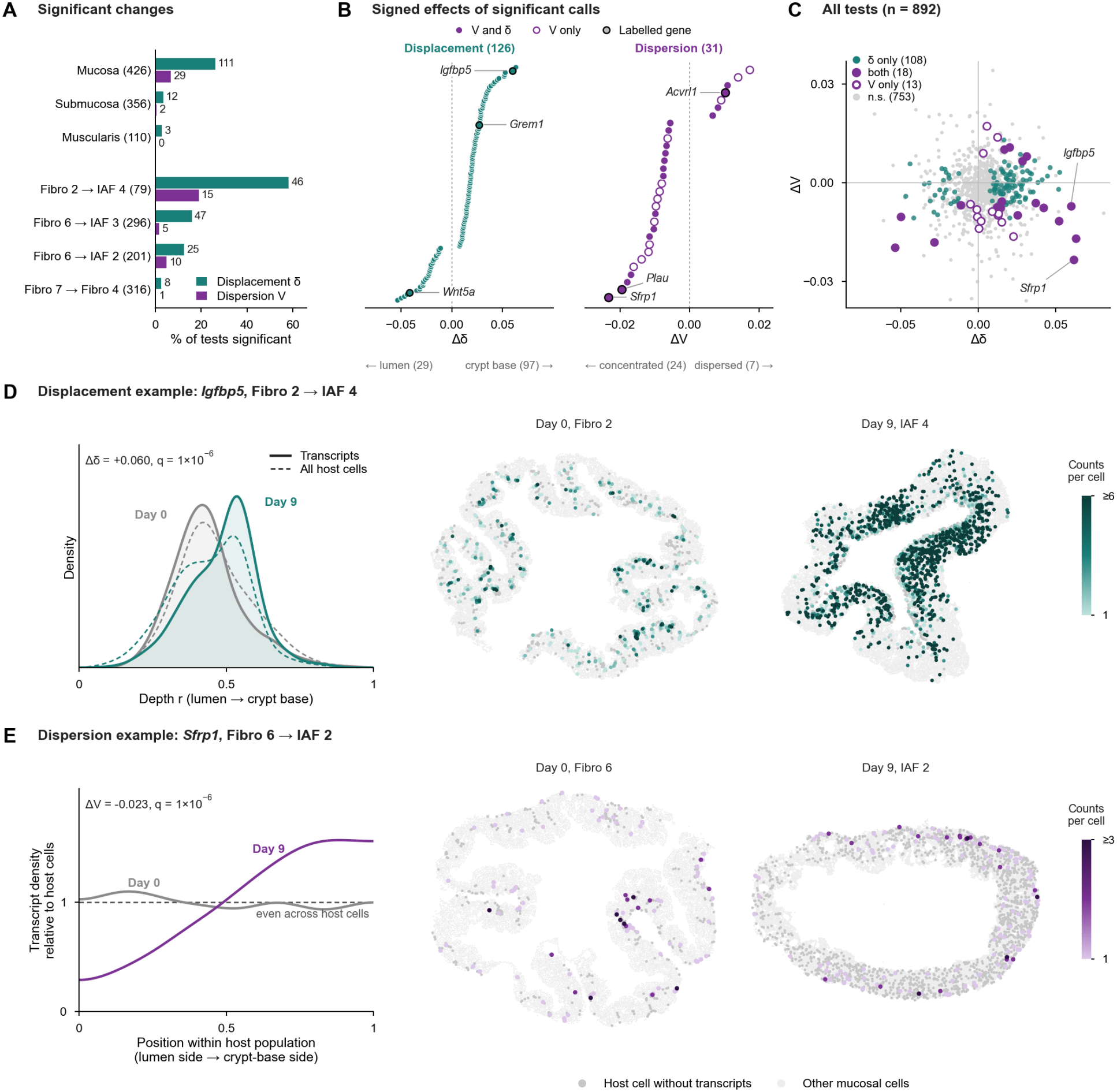
Directional displacement and relative dispersion of gene expression within corresponding fibroblast populations during DSS colitis. **(A)** Percentage of gene-level tests showing significant changes in directional displacement *δ* (teal) or relative dispersion *V* (purple), grouped by anatomical layer and fibroblast correspondence. Numbers in parentheses indicate the total number of tests, and numbers at the ends of bars indicate significant calls. **(B)** Signed cross-condition contrasts for 126 significant displacement calls (Δ*δ*) and 31 significant dispersion calls (Δ*V* ), ordered by effect size. Contrasts are calculated as the Day 9 estimate minus the Day 0 estimate. Positive Δ*δ* indicates displacement toward the crypt base, whereas negative Δ*V* indicates greater concentration of expression relative to the host population. Counts indicate the number of significant calls in each direction. For *V*, filled circles indicate calls also significant for *δ*, whereas open circles indicate *V* -only calls. Black outlines highlight the representative genes shown in panels D and E and selected genes from the benchmarking analysis (Section 2.4). **(C)** Relationship between directional displacement (Δ*δ*) and relative dispersion (Δ*V* ) across all 892 gene–correspondence–layer comparisons, colored according to statistical significance for each measure. **(D)** Directional displacement of *Igfbp5* in the Fibro 2 → IAF 4 correspondence. Left, pooled positional densities of gene transcripts (solid lines) and host cells (dashed lines) along normalized mucosal depth *r* at Day 0 and Day 9. The displacement statistic *δ* represents the difference between transcript-weighted and host-cell mean positions. Right, representative Day 0 and Day 9 mucosal sections corresponding to those in Figure 1.

Among the genes exhibiting directional displacement, *Igfbp5* showed a reversal in population-relative localization within the Fibro 2 → IAF 4 correspondence. Its expression shifted from a slight luminal preference in healthy fibroblasts to enrichment toward the crypt base in inflammation-associated fibroblasts (Figure 6D). This observation is of particular interest given the involvement of mesenchymal *Igfbp5* in epithelial regeneration following intestinal injury. Previous work showed that excessive mesenchymal *Igfbp5* expression impaired epithelial IGF signaling and regeneration after DSS-induced injury [16]. Our findings reveal a spatial dimension to this signaling context, suggesting that the localization of *Igfbp5* expression relative to its host fibroblast population changes during inflammatory remodeling.

The dispersion statistic *V* provided a complementary characterization of *Sfrp1* in the Fibro 6 → IAF 2 correspondence. Whereas its expression was relatively broadly distributed among healthy fibroblasts, it became more concentrated toward the crypt-base side of inflammation-associated fibroblasts (Figure 6E). *Sfrp1* encodes a secreted modulator of Wnt signaling and has previously been associated with crypt-base fibroblasts, which contribute to the signaling environment of the intestinal epithelial niche [17]. The observed redistribution suggests that the spatial organization of Wnt-related mesenchymal expression may be altered during inflammation. Notably, *Sfrp1* also exhibited directional displacement, illustrating how the two statistics characterize different aspects of the same spatial expression change. These findings demonstrate how population-relative localization can reveal distinct patterns of molecular remodeling within anatomically corresponding fibroblast populations.

Host cells are colored by transcript count, with non-expressing host cells shown in gray and other mucosal cells in light gray. Only the mucosa, the anatomical layer used for testing, is displayed. **(E)** Relative dispersion of *Sfrp1* in the Fibro 6 → IAF 2 correspondence, representing the most significant dispersion change. Left, pooled transcript distributions along normalized host-cell rank at Day 0 and Day 9, with a dashed horizontal line at 1 indicating uniform expression relative to the host population. Right, representative mucosal sections displayed as in panel D, selected according to the proximity of their section-level *V* estimates to the corresponding condition-specific pooled estimates.

### 2.6 Population-relative gene localization reveals distinct spatial patterns in inflammatory skin

To examine the applicability of AnatoCoRe beyond intestinal inflammation, we analyzed an independent MERFISH atlas of MC903-induced skin inflammation [8]. Using tissue-intrinsic dermal coordinates, we compared the anatomical distributions of healthy papillary and reticular fibroblasts with pro-inflammatory fibroblasts across disease stages. Both reference populations showed increasing anatomical similarity to pro-inflammatory fibroblasts, with the highest correspondence rankings at Days 6 and 12 (Figure 7A).

**Figure 7:**
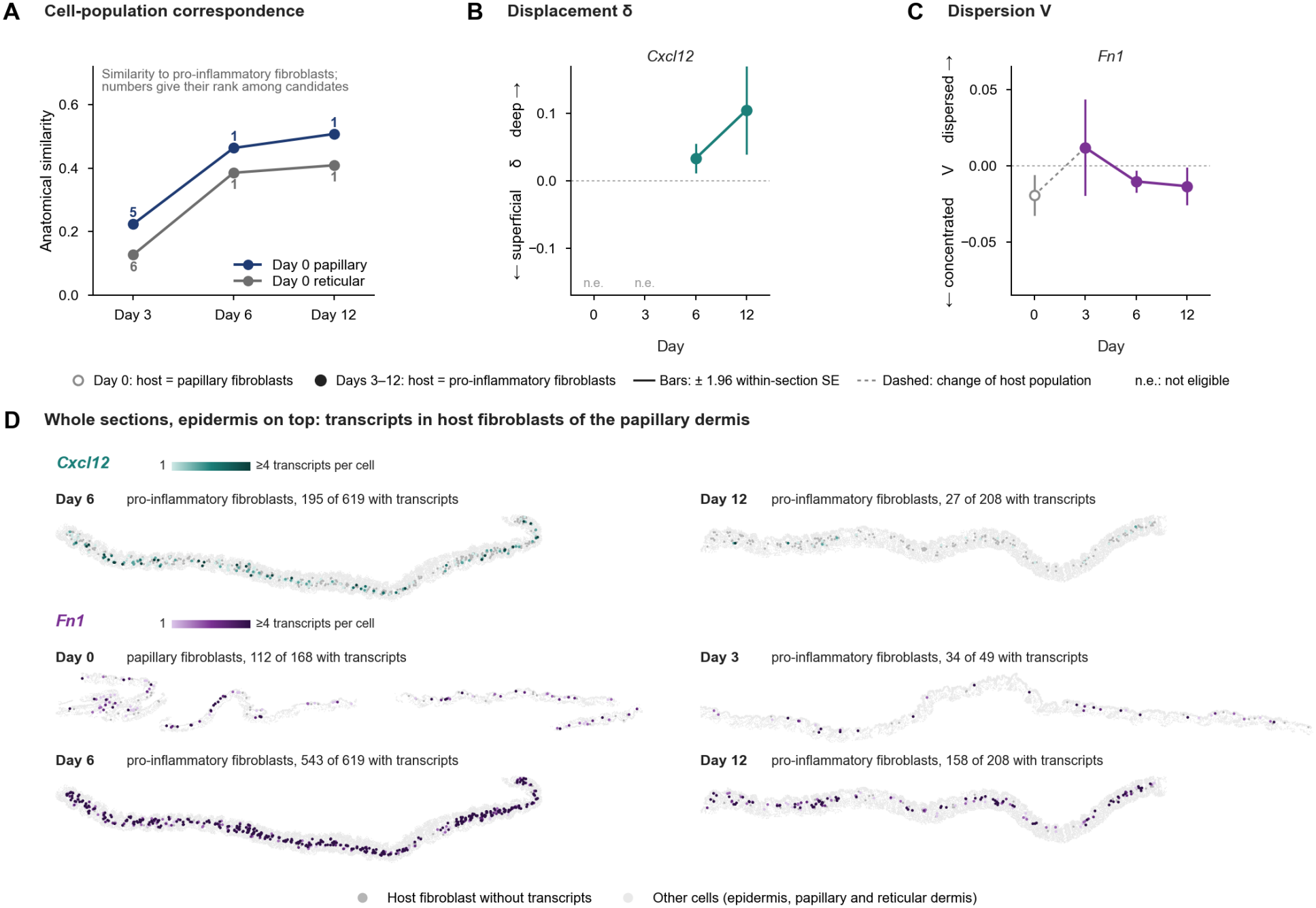
Anatomical correspondence and population-relative gene localization during MC903-induced skin inflammation. (A) Anatomical similarity between Day 0 papillary or reticular fibroblasts and pro-inflammatory fibroblasts at Days 3, 6 and 12, aggregated across dermal compartments. Numbers indicate the rank of pro-inflammatory fibroblasts among candidate populations for each Day 0 reference population. At Days 6 and 12, pro-inflammatory fibroblasts ranked first for both reference populations. (B) Population-relative directional displacement *δ* for *Cxcl12* within the papillary dermis, using papillary fibroblasts as the host population at Day 0 and pro-inflammatory fibroblasts thereafter. Positive values indicate localization toward the deeper side of the papillary dermis relative to the host-cell distribution, whereas negative values indicate localization toward its superficial (epidermal) side. (C) Population-relative dispersion *V* for *Fn1* within the papillary dermis, using the same host populations. Negative values indicate greater spatial concentration relative to host cells, whereas positive values indicate greater dispersion. Error bars in panels B and C represent *±* 1.96 within-section standard errors. Dashed connecting lines indicate changes in the host population, and n.e. denotes stages ineligible for estimation because of insufficient transcript counts. (D) Whole-section MERFISH maps of neck skin, displayed at a common scale with the epidermis oriented upward. Maps show *Cxcl12* at Days 6 and 12 and *Fn1* at Days 0, 3, 6 and 12 within the corresponding host fibroblast populations (papillary fibroblasts at Day 0 and pro-inflammatory fibroblasts thereafter). Gene-expressing host cells are colored according to transcript count, non-expressing host fibroblasts are shown in gray, and other cells in the epidermis and dermis are shown in light gray. Only eligible stages are displayed. All sections originated from neck skin within the same acquisition batch, with one section per stage.

At the gene level, *Cxcl12* was localized toward the deeper side of the papillary dermis relative to its host fibroblasts at Days 6 and 12, with positive population-relative displacement estimates of approximately 0.03 and 0.11, respectively (Figure 7B,D). This pattern is in line with previous observations that CXCL12-expressing fibroblasts are enriched in deeper dermal compartments, where they participate in inflammatory signaling and immune-cell recruitment [8, 18]. In particular, Cavagnero et al. identified CXCL12-positive dermal fibroblasts with preferential localization in deeper skin compartments while the within-compartment shift observed here is in the same direction.

The relative dispersion statistic *V* provided a complementary description of *Fn1* localization within these fibroblast populations (Figure 7C,D). *Fn1* exhibited negative relative dispersion estimates at Days 0, 6 and 12 (*V* = −0.020, −0.010 and −0.014), indicating expression concentrated within a narrower portion of the host population’s positional distribution, whereas its Day 3 estimate was closer to zero. *Fn1* encodes fibronectin, an extracellular-matrix glycoprotein involved in dermal fibroblast function and cutaneous wound repair [19]. These observations illustrate how directional displacement and relative dispersion characterize distinct aspects of spatial gene-expression organization within inflammatory fibroblast populations.

## 3 Discussion

### Anatomical correspondence beyond spatial alignment

AnatoCoRe uses tissue-intrinsic coordinates to compare cell populations across remodeled tissues without requiring explicit spatial registration. By representing populations through their anatomical distributions, the approach identifies spatial relationships that remain interpretable despite changes in tissue morphology and cellular composition. In our benchmark, normalized positional similarity showed a weaker association with candidate abundance than the coupling-based scores of competing methods, suggesting reduced sensitivity to differences in population size. However, anatomical similarity does not necessarily imply common lineage or direct cell-state transition. Positional correspondence should therefore be interpreted as complementary to molecular and lineage-based evidence.

### Population-relative gene localization

The proposed statistics characterize complementary aspects of gene-expression localization relative to the host population. Directional displacement *δ* measures shifts in transcript-weighted mean position relative to the host-cell population, while relative dispersion *V* captures changes in the spatial concentration or spread of gene expression. This distinction is important because genes may undergo spatial reorganization without a corresponding change in mean position. Targeted simulations demonstrated the utility of distinguishing these patterns, although the simulated targets were defined by the spatial properties measured by the proposed statistics, rather than by general spatial variability. In DSS colitis, crypt-directed repositioning of *Igfbp5* and changes in relative dispersion among other fibroblast-associated genes illustrated how these measures can reveal distinct aspects of inflammatory remodeling. The skin analysis provided additional examples of spatially structured expression within inflammatory fibroblast populations. These analyses complement differential expression and existing approaches for detecting spatially variable genes by quantifying specific, anatomically interpretable features of localization.

### Statistical assumptions and limitations

AnatoCoRe depends on identifiable anatomical reference structures and represents position using a single depth coordinate within each layer. Although this representation facilitates comparisons across remodeled sections, it may not capture spatial variation along additional anatomical axes. Moreover, *δ* summarizes mean displacement and *V* summarizes relative dispersion; neither fully characterizes more complex changes in expression shape. Statistical power, particularly for *V*, also depends on transcript coverage. Our section-level inference assumes that the analyzed sections provide sufficiently independent replicates, but sections originating from the same animal may exhibit correlated biological variation. The skin dataset includes only one section per analyzed time point, limiting its gene-level results to descriptive comparisons. Future extensions could incorporate animal-level hierarchical models, additional anatomical coordinates, and more general measures of distributional change.

### Conclusion

By combining anatomical correspondence with population-relative measures of directional displacement and dispersion, our framework provides an interpretable characterization of cellular and molecular spatial organization across tissue states. These complementary analyses offer a way to investigate spatial remodeling without requiring cross-section alignment and distinguish specific patterns of gene localization from broader changes in cellular organization.

## 4 Methods

### 4.1 Overview

AnatoCoRe compares the organization of cell populations and the localization of gene expression between tissue states without registering tissue sections to one another. The input is a set of spatial transcriptomic sections indexed by *s*, each collected under a condition *c*(*s*) ∈ {0, 1} . Every cell *i* of section *s* has a two-dimensional position, an annotated population *a*, an anatomical layer *h*, and a transcript count *n*_*igs*_ for each gene *g*. The analysis has three stages, each carried out within sections and combined across sections only at the level of summary statistics: (i) a tissue-intrinsic depth coordinate is constructed for every layer of every section; (ii) populations of the two conditions are compared through the distributions of their depth coordinates, giving a correspondence score between populations; (iii) for a pair of corresponding populations, the localization of each gene relative to the cells of that population is summarized by two section-level statistics, the directional displacement *δ* and the relative dispersion *V*, which are pooled across sections and contrasted between conditions.

### 4.2 Tissue-intrinsic coordinates

#### Anatomical layers

In the DSS-colitis MERFISH atlas [2], cells were assigned to mucosa, submucosa or muscularis according to the published tissue-neighborhood annotation of each cell. In the MC903 skin MERFISH atlas [8], compartments were defined geometrically.

For the MC903-induced skin inflammation atlas, anatomical compartments were defined using the epidermal surface, dermal adipose tissue and panniculus carnosus as reference structures. These landmarks follow the established organization of mouse skin, in which papillary and reticular dermal compartments occupy distinct depths above dermal adipose tissue and the underlying muscle layer [4, 20, 21].

The skin surface was identified as the connected sheet of interfollicular and stressed keratinocytes. Each keratinocyte was connected to its ten nearest keratinocyte neighbors within 40 *µ*m, and connected components containing at least 300 cells were retained to exclude isolated keratinocyte populations associated with deeper hair follicles. The depth of each cell was defined as its distance to the nearest keratinocyte in the retained surface sheet.

Two section-specific anatomical boundaries were subsequently estimated. The onset of dermal adipose tissue, *b*_fat_, was defined as the 10th percentile of adipocyte depths, constrained to lie between 80 and 350 *µ*m, with a fallback value of 150 *µ*m for sections containing fewer than 30 adipocytes. The panniculus carnosus boundary, *b*_mus_, was defined as the median depth of muscle cells located more than 50 *µ*m below *b*_fat_, provided at least 100 such cells were available.

Using these boundaries, cells were assigned to the epidermis (depth ≤ 10 *µ*m), papillary dermis (10 *µ*m to 0.4 *b*_fat_), reticular dermis (0.4 *b*_fat_ to *b*_fat_), subcutis (*b*_fat_ to *b*_mus_), or subfascial tissue (beyond *b*_mus_). The papillary–reticular boundary was operationally defined at 40% of the section-specific surface-to-fat depth, allowing the compartment definition to scale with differences in skin thickness across sections. No fibroblast, immune-cell or neighborhood annotations were used to determine these anatomical compartments.

#### Depth coordinate

Within each layer of each section, a smooth reference curve following the long axis of the layer was fitted to cell positions using MorphoGAM [14]. Each cell was assigned a signed orthogonal distance from the fitted curve, which MorphoGAM normalizes to [0, 1] using the minimum and maximum distances within the section and layer. In the colon, the curve of each layer was either fitted automatically by MorphoGAM or, when the automatic fit did not follow the layer, traced manually with the interactive curve tool of MorphoGAM; cells were projected onto the curve in the same way in both cases. In the skin, all curves were fitted automatically as open curves, with the number of nearest neighbors chosen adaptively between 15 and 105.

#### Orientation

The sign of the orthogonal distance is arbitrary, so each layer was oriented after fitting so that *r* = 0 lies on the luminal side and *r* = 1 on the outer side in the colon, and *r* = 0 on the epidermal side and *r* = 1 on the deep side in the skin.

### 4.3 Cell-population correspondence

#### Positional similarity for one pair of sections

Consider a section *s* of condition 0 and a section *s*^*′*^ of condition 1, a population *a* of *s* and a population *b* of *s*^*′*^. A population is evaluated in a layer if it has at least 30 cells in that layer of its section. For each layer *h* in which both populations are evaluated, the densities *p*_*h*_ and *q*_*h*_ of their depth coordinates are estimated by Gaussian kernel smoothing on a grid of 512 points on [0, 1]. One bandwidth is used per layer and section pair: twice the Silverman rule-of-thumb bandwidth computed from the depth coordinates of all cells of the analyzed lineage in that layer of the two sections. The densities are compared by the Jensen–Shannon distance

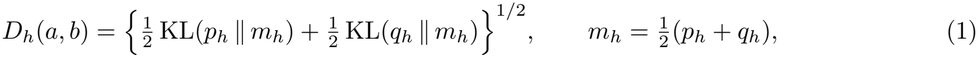

and converted to a similarity *S*_*h*_(*a, b*) = exp *{*−*D*_*h*_(*a, b*)*/σ*_*h*_ }, where *σ*_*h*_ is the median of *D*_*h*_ over all evaluated population pairs of that layer and section pair. Layers are combined with weights 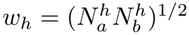, where 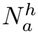 is the number of cells of population *a* in layer *h*, and the result is multiplied by the overlap of the two populations’ layer occupancies,

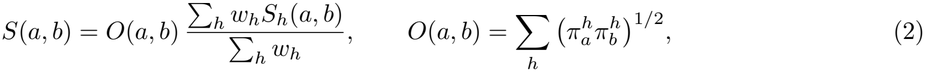

where 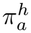 is the fraction of the cells of population *a* that lie in layer *h* and the first sum runs over the layers in which both populations are evaluated. If no such layer exists, *S*(*a, b*) is undefined and *b* is not a candidate for *a* in that section pair. The similarity uses only the depth coordinates and the numbers of cells; no gene expression and no cell-to-cell matching are involved.

#### Ranking and evaluation in the colon atlas

The similarity was computed among the fibroblast-lineage populations for all 10 *×* 21 = 210 pairs of a Day 0 and a Day 9 section. Within a section pair, the Day 9 populations with a defined similarity to a given Day 0 population are its candidates, ranked by decreasing similarity (ties receive the smaller rank). Three correspondences supported by the atlas were used as references: Fibro 2 → IAF 4, Fibro 6 → IAF 2 or IAF 3 (the better-ranked of the two candidate populations), and Fibro 7 → Fibro 4 [2]. A reference correspondence is evaluable in a section pair if its target is among at least two candidates, which gave 590 comparisons (180, 200 and 210 for the three correspondences, in the order above). We report the proportion of comparisons in which the target is ranked first or within the first three, and the normalized rank (rank −1)*/*(number of candidates −1). The pooled similarity matrix shown in the figures is the mean of *S*(*a, b*) over the section pairs in which it is defined, displayed for entries defined in at least 10 pairs.

#### Comparison with alignment-based methods

moscot [15], PASTE2 [9], SLAT [11] and STalign [10] were applied to the fibroblast-lineage cells of each of the 210 section pairs, using all cells of both sections. moscot was run as a fused Gromov–Wasserstein alignment problem on spatial coordinates and the first 50 principal components of expression (*α* = 0.5, *ε* = 0.01); PASTE2 as a partial pairwise alignment with overlap fraction *s* = 0.99; SLAT on *k*-nearest-neighbor spatial graphs (*k* = 10) and log-normalized expression, with each Day 9 cell assigned to its 20 most similar Day 0 cells in the learned embedding in proportion to their cosine similarity; and STalign by diffeomorphic registration (LDDMM, 200 iterations) of the cell densities rasterized at a resolution of 30 coordinate units, followed by a Gaussian-kernel soft assignment between the registered cells with bandwidth twice the nearest-neighbor spacing. For each method the cell-by-cell coupling or assignment matrix was aggregated to a population-by-population matrix by summing its mass over the cells of each pair of populations, considering populations with at least 30 cells in the section. The resulting matrices were ranked and evaluated exactly as described above, on the same 590 comparisons. The dependence of each method’s score on the abundance of the candidate population was quantified by the Spearman correlation, within section pairs, between the score of a candidate and its number of cells at Day 9.

### 4.4 Population-relative gene localization

For a gene *g*, consider the cells of one population in one layer of one section, ℐ, with *N* = |*ℐ*|, depth coordinates *r*_*i*_ and counts *n*_*i*_ = *n*_*igs*_. All cells of the population are included, whether or not they contain transcripts of the gene. Raw transcript counts were used in both the colon and skin analyses. Let 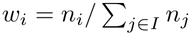 denote the fraction of a gene’s transcripts detected in cell *i*.

#### Directional displacement

The displacement is the transcript-weighted mean depth minus the mean depth of the population,

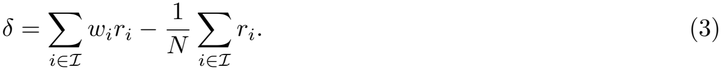

A positive value indicates that the transcript-weighted mean position lies deeper than the mean position of the host-cell population, and *δ* = 0 when transcripts are spread over the population in proportion to its cells. If counts are exchangeable across the cells of the population (no relation between position and expression), the variance of *δ* conditional on the observed positions and counts is

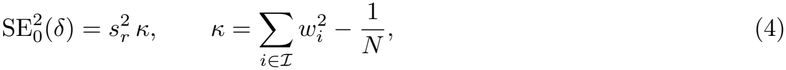

where 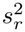 is the sample variance of the depth coordinates (denominator *N* − 1). The quantity *κ* decreases with the number of transcripts and with the number of cells that carry them, so SE_0_ measures how precisely the section determines *δ*.

#### Relative dispersion

To describe the spread of a gene’s transcripts over the population independently of the shape of the depth distribution, depth is replaced by the rank of the cell within its population, 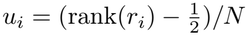 with tied cells sharing the average rank. With 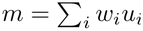,

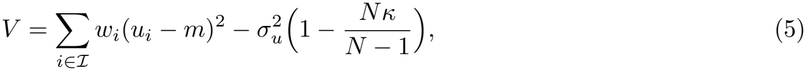

where 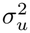 is the variance of the ranks with denominator *N* . The second term is the expectation of the first under exchangeability, so that *V* has expectation zero when the transcripts are spread like the cells; *V <* 0 indicates transcripts more concentrated than the population and *V >* 0 transcripts more dispersed. Its standard error is approximated by

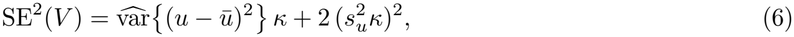

Because *V* is centered at the transcripts’ own mean rank, a displacement of the transcripts toward one side of the population also reduces *V* ; for a purely linear gradient the reduction is approximately the square of the displacement on the rank scale.

#### Eligible sections

A section contributes to a gene, population and layer if the population has at least 30 cells in that layer and 0 *<* SE_0_(*δ*) *<* 0.05. The same sections are used for *δ* and for *V* . No minimum number of transcripts is imposed beyond this precision requirement.

### 4.5 Cross-condition inference

#### Pooling across sections

For a pair of corresponding populations (*a, b*), a layer and a gene, the statistic is computed in population *a* in the sections of condition 0 and in population *b* in the sections of condition 1. Within each condition, the estimates 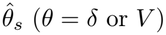 of the eligible sections are combined by a random-effects meta-analysis,

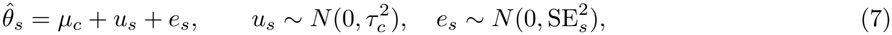

with the between-section variance 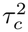 estimated by restricted maximum likelihood and the standard error of 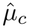 obtained with the Knapp–Hartung adjustment [22], as implemented in `metafor` [23]. Confidence intervals for *µ*_*c*_ use the *t* distribution with *k*_*c*_ − 1 degrees of freedom, where *k*_*c*_ is the number of eligible sections. At least three eligible sections are required in each condition. Sections are the units of replication.

#### Contrast between conditions

The change between conditions, 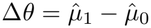, is tested with a two-sided *t* test with standard error 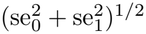 and Welch–Satterthwaite degrees of freedom

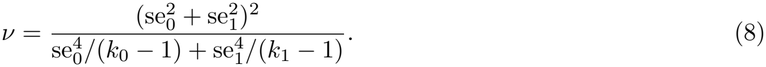

#### Tested comparisons and multiple testing

In the colon atlas, gene-level analysis was restricted to the four atlas-supported correspondences (Fibro 2 → IAF 4, Fibro 6 → IAF 2, Fibro 6 → IAF 3, Fibro 7 → Fibro 4) and carried out separately in each layer. A gene was tested for a correspondence and layer if it was expressed in the Day 0 population and in the Day 9 population according to the detection threshold of the atlas, and if at least half of the available sections of each condition were eligible. This gave 892 gene-by-correspondence-by-layer comparisons in eight correspondence-by-layer families (79 to 150 comparisons per family); the remaining four combinations of correspondence and layer contained no testable gene. *P* values were adjusted by the Benjamini–Hochberg procedure [24] separately within each family and separately for *δ* and *V*, and changes with *q <* 0.05 were called significant.

#### Classes of displacement change

Significant displacement changes were described by the two condition-specific estimates. A condition is called positioned if the 95% confidence interval of its pooled *δ* excludes zero. A change is *gained* if only Day 9 is positioned, *lost* if only Day 0 is positioned, *reversed* if both are positioned with opposite signs, and *amplified* or *dampened* if both are positioned with the same sign and the magnitude is larger or smaller at Day 9. These classes are descriptive and were not used for testing.

### 4.6 Simulations for the calibration of *δ* **and** *V*

#### Substrate and designs

All simulations used the observed depth coordinates of the 10,211 Fibro 2 cells in the mucosa of the ten Day 0 colon sections (902 to 1,232 cells per section). A simulated section was generated by drawing a number of cells equal to that of a randomly chosen observed section and sampling their depths with replacement from the pooled coordinates. A design consisted of two conditions of 10 simulated sections each (20 in additional runs); sections were generated independently.

#### Counts

For a gene in a simulated section, counts were drawn as *Y*_*i*_ ∼ NB(*µ*_*i*_, size = 1) with *µ*_*i*_ = *M p*_*i*_, where *p*_*i*_ ≥ 0, ∑ _*i*_ *p*_*i*_ = 1, is the expected share of the gene’s transcripts in cell *i* and *M* = 64 is the expected number of transcripts in the section (27 and 331 in additional runs). The true displacement and dispersion of a gene are those of *p*, computed before counts are drawn.

#### Calibration of *δ*

Shares followed a log-linear gradient in standardized depth *z*_*i*_, *p*_*i*_ ∝ exp(*θ*_*s*_*z*_*i*_), with a section-specific slope 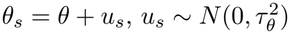, and *τ*_*θ*_ ∈ {0, 0.05, 0.15, 0.30} controlling the heterogeneity between sections. The slope was calibrated numerically to displacement differences |Δ*δ*| ∈ {0.025, 0.05, 0.075} . Null scenarios had no gradient or the same gradient in both conditions; alternatives had a gradient gained or reversed in the second condition. Type I error was estimated from 200 designs of 50 null genes per scenario, and power from 200 designs with one non-null gene, at a nominal level of 0.05. The false discovery rate was estimated from 50 panels of 400 null and 100 non-null genes (|Δ*δ*| = 0.05, *τ*_*θ*_ = 0.15) with the Benjamini–Hochberg procedure applied within each panel. Specificity scenarios changed, in turn, the position of the whole population, the total abundance of the gene, and the shape of the expression profile while keeping the population-relative mean position fixed. Additional runs examined fixed-effect pooling in place of the random-effects model, bias and confidence-interval coverage of the pooled estimate, and the depth distributions of other populations. Every simulated dataset was analyzed with the estimators, eligibility rule, pooling and contrast described above.

#### Calibration of *V*

To vary dispersion without changing displacement, and conversely, the Day 9 shares of a gene were obtained from its Day 0 shares *p*^(0)^ by a two-parameter modification, 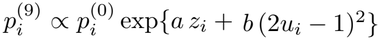, with (*a, b*) solved in every section by Newton iteration so that the true changes (Δ*δ*, Δ*V* ) of that section equal their targets (residual below 10^−8^). Heterogeneity between sections was then added as a random log-linear tilt in depth with standard deviation *τ*_*θ*_ = 0.05. Thirteen null scenarios for *V* (including unchanged genes, pure displacement changes, shape changes that preserve *δ* and *V*, and abundance changes) and alternatives with Δ*V* ∈{*±*0.005, *±*0.01, *±*0.02} were each evaluated on 200 designs of 10 genes, with 10 and with 20 sections per condition. The false discovery rate was estimated from 200 panels of 100 genes containing 20 non-null genes ( |Δ*V*| = 0.01 or 0.02). The simulations for *δ* and for *V* are separate designs and their operating characteristics are reported separately; heterogeneity between sections in the spread of expression was not simulated.

### 4.7 Targeted gene-ranking benchmark

#### Simulated datasets

Each dataset contained 100 genes in two conditions of 10 simulated sections, generated as above with the two-parameter modification or, with equal probability for spatially changing genes, a localized modification that adds or removes expression around one position; the baseline profile of every gene was drawn from six shapes (flat, gradient, nonlinear, two single peaks, bimodal). One gene was the target. In the directional settings the target had |Δ*δ*| = 0.05 and Δ*V* = 0; in the dispersion settings it had |Δ*V*| = 0.01 and Δ*δ* = 0; the sign was random. In the settings shown in the main text, two thirds of the 99 non-target genes carried the other kind of spatial change (dispersion changes for a directional target, with |Δ*V*| = 0.005, 0.01 or 0.02; directional changes for a dispersion target, with |Δ*δ*| = 0.0125, 0.025 or 0.05, for weak, moderate and strong competition) and one third a change of profile shape that preserves both *δ* and *V* . In a second group of settings the non-target genes were a mixture of spatial changes, shape changes, changes of abundance only (1.5-, 2- or 3-fold) and unchanged genes. Each of the twelve settings was replicated 200 times, and all methods were applied to the same count matrices.

#### Methods compared and ranking statistics

Every method received the same cells and the same depth information, either as the depth coordinate *r* itself or as its rank *u* within the population. The depth *r* was used by *δ*, MorphoGAM and River; the rank *u* was used by *V*, the three regression baselines and DESpace2. Each method produced one score per gene, by which the 100 genes were ranked; a gene for which a method returned no statistic was ranked last, and ties received the average rank. The ranking statistics were fixed before the results of MorphoGAM and River were examined.

- *AnatoCoRe (δ and V )*: the absolute value of the contrast Δ*δ* or Δ*V* .
- *NB-linear and NB-quadratic*: in each section, a negative-binomial regression of the count on the first two Legendre polynomials of *x* = 2*u*− 1, 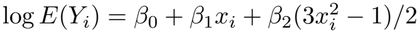, fitted with `mgcv` [25]. The section-level estimates of *β*_1_ (linear) and of *β*_2_ (quadratic) were each pooled and contrasted exactly as *δ* and *V* (Equations 7 and 8), and genes were ranked by the absolute contrast.
- *NB-spline*: the same procedure with a natural cubic spline of *u* with four degrees of freedom (knots at 0.25, 0.5 and 0.75); each of the four coefficients was pooled and contrasted, and the gene was scored by the smallest of the four *P* values with a Bonferroni correction.
- *MorphoGAM* [14] (version 1.2.0): fitted to each section separately. MorphoGAM does not test differences between conditions, so we summarized it as follows: the fitted smooth function of depth of each section was evaluated on a common grid and averaged within condition, and a gene was scored by the largest absolute difference between the two condition means. A section was used if it had at least 10 transcripts of the gene, and at least three sections per condition were required. In the simulations, which have a single coordinate, the model contained the depth smooth only.
- *DESpace2* [12]: each section was divided into five bins of equal numbers of cells along *u*, used as spatial domains, with sections as samples and condition as the group; genes were ranked by the *P* value of the quasi-likelihood test of differential spatial patterns.
- *River* [13]: the published implementation was trained to predict the condition of a cell from its log-normalized expression and its coordinate (100 epochs). Genes were scored by the Borda count of their ranks under the three attribution methods used by River (integrated gradients, DeepLIFT SHAP and gradient SHAP), averaged over five training seeds.

Again, NB-linear, NB-quadratic and NB-spline are baselines constructed for this study; MorphoGAM, DESpace2 and River are published methods applied through the adaptations described above. Performance was measured by the rank of the target gene and by the proportion of datasets in which it ranked within the first five.

#### Colon atlas

The same eight methods were applied to the tested comparisons of the colon atlas, family by family, using the cells of the Day 0 population in Day 0 sections and of the corresponding Day 9 population in Day 9 sections. The regression baselines used the sections eligible for *δ* and *V* . DESpace2 was run on all genes of the panel in sections with at least 30 cells of the population. MorphoGAM was run with its default model, which contains smooth functions of the position along the curve and of depth, and with the total transcript count of each cell as offset. River was trained on all 940 genes of the panel and ranked among the tested genes. Of the 892 tested comparisons, 14 were left out of the ranking because one of the regression baselines could not be fitted in at least three sections per condition and therefore returned no statistic; the remaining 878 comparisons, for which *δ, V*, the three regression baselines and DESpace2 all returned a statistic, were ranked. Ranks were computed within each family and normalized by the number of genes ranked in that family. Agreement between methods was summarized by the median normalized rank that each method assigned to the ten genes ranked highest by *δ* or by *V* in each family. The genes displayed as examples were selected after all rankings were known, among genes with *q <* 0.05 and a rank of at most 10 for the statistic shown, that are expressed in fibroblasts in the atlas.

### 4.8 Implementation

Coordinates were constructed with MorphoGAM 1.2.0. The correspondence and gene-level analyses were implemented in R (version 4.6.1) with `metafor` 5.0.1 for the meta-analysis, `mgcv` 1.9.4 for the regression baselines and DESpace 2.4.0. The comparison methods for population correspondence and River were run in Python on a computing cluster. Random seeds were fixed for all simulations and for the training of River.

### 4.9 Datasets

#### DSS-colitis colon atlas

We used the mouse colon MERFISH atlas of Cadinu et al. [2], with the published cell-population and tissue-neighborhood annotations and raw transcript counts. The analysis compared healthy colon with colon at Day 9 of DSS treatment; four further Day 9 sections, in which the cells of a layer were too scattered to fit a smooth curve, were not used.

#### MC903 skin atlas

We used the mouse skin MERFISH atlas of Imanishi et al. [8], with the published population annotations and raw transcript counts. We analyzed the four neck-skin sections of the MC903 time course that were profiled in the same experimental run (Day 0, 3, 6 and 12). The time course is represented by one section per time point, so cross-condition testing was not performed: we report the positional similarity between populations of pairs of sections, and section-level *δ* and *V* with their within-section standard errors, descriptively.

## 4.10 Code availability

The source code and implementation of the proposed framework are available at https://github.com/ShuyingHan410/tissue-intrinsic-repositioning (MIT license)

## 5 Supplementary Figures

**Figure S1:**
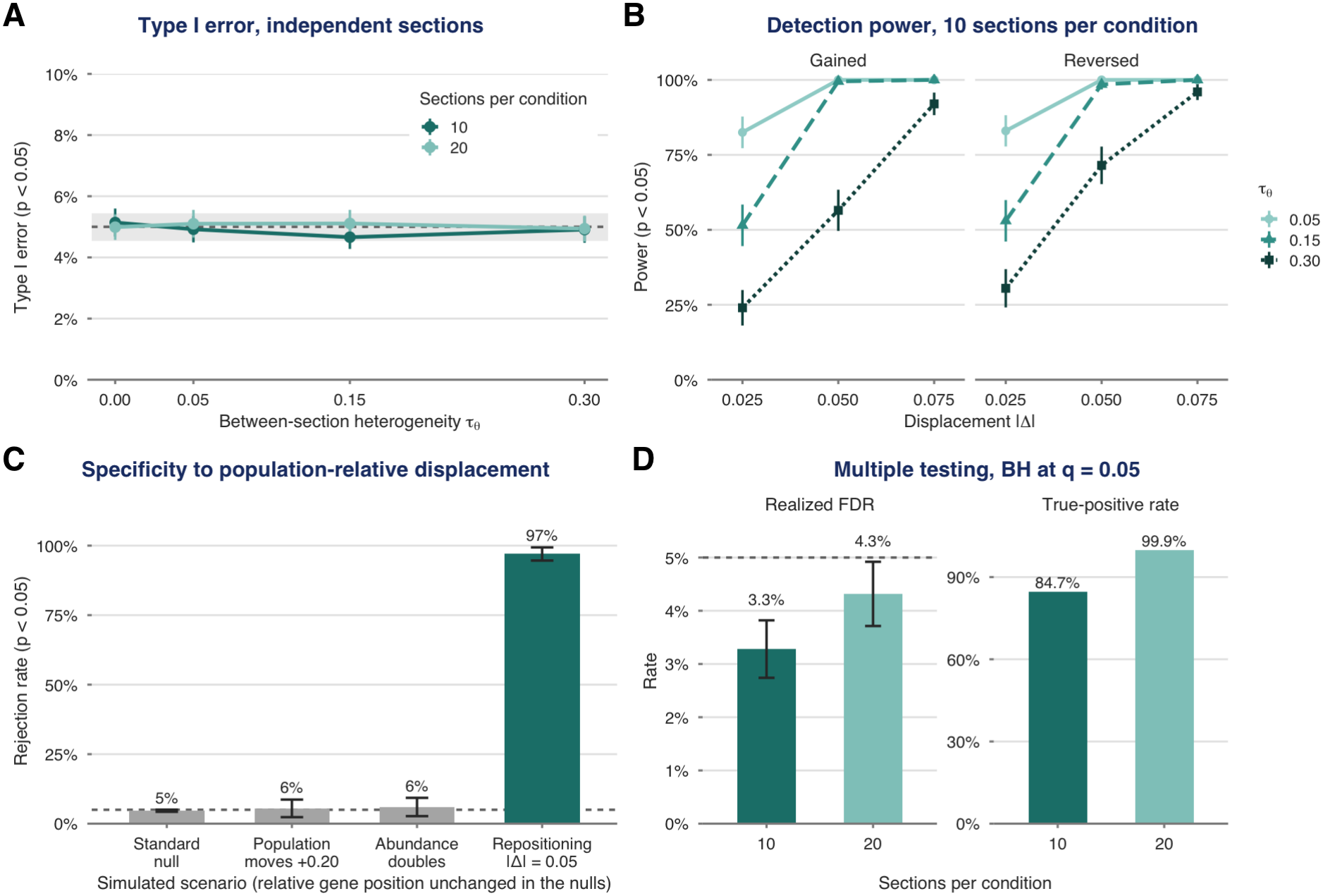
Statistical calibration, power and specificity of directional displacement *δ*. **(A)** Empirical Type I error under independent-section simulations across levels of between-section heterogeneity, with 10 or 20 sections per condition. **(B)** Detection power for the two directional-change scenarios across effect sizes and levels of between-section heterogeneity, using 10 sections per condition. **(C)** Rejection rates under the null, population movement and transcript-abundance changes, compared with a true directional repositioning scenario. **(D)** Realized false discovery rate and true-positive rate under Benjamini–Hochberg correction at *q* = 0.05, with 10 or 20 sections per condition. Dashed horizontal lines indicate the nominal 5% level where applicable; error bars show simulation uncertainty.

**Figure S2:**
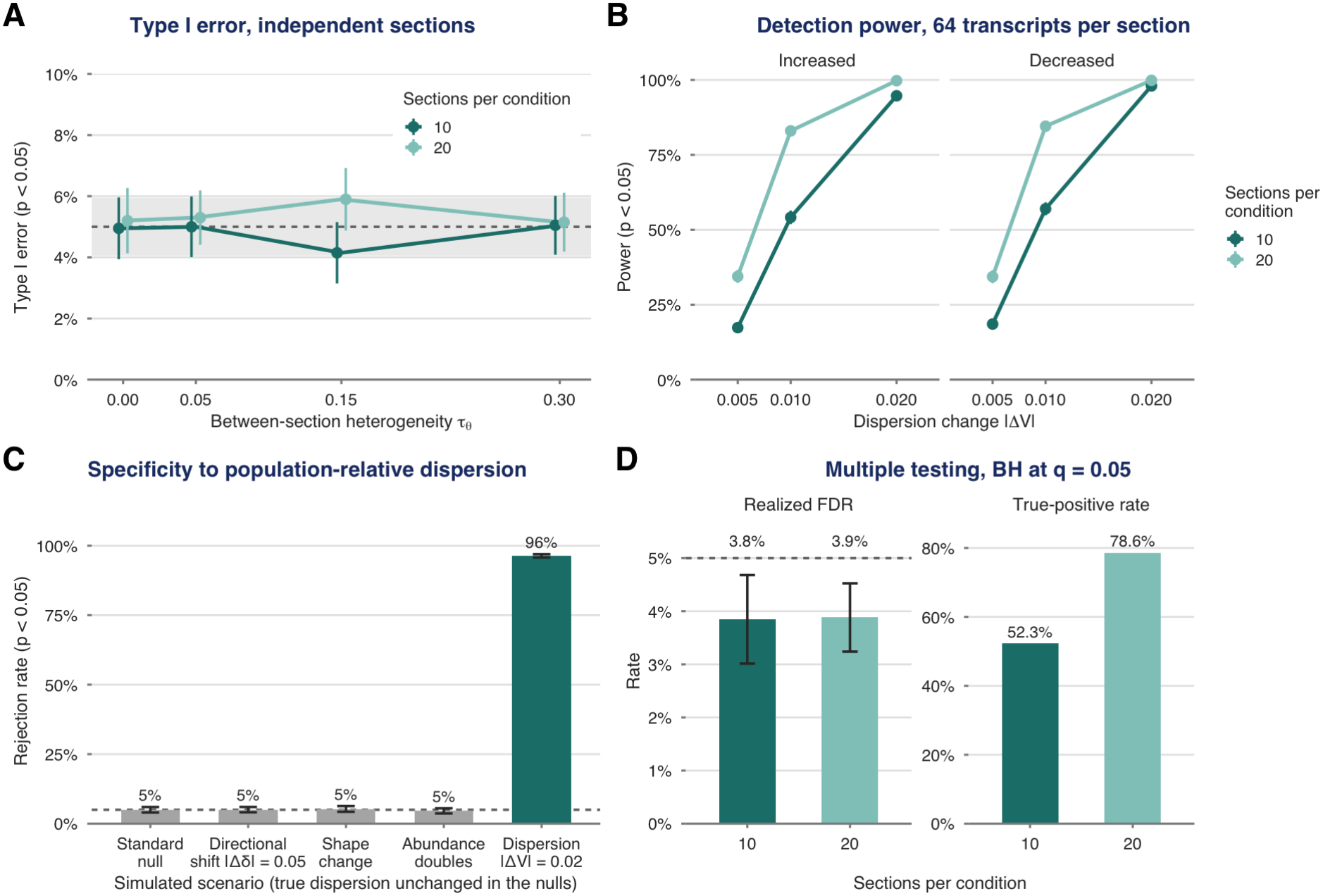
Statistical calibration, power and specificity of relative dispersion *V* . **(A)** Empirical Type I error under independent-section simulations across levels of between-section heterogeneity. **(B)** Detection power for increased and decreased dispersion across effect sizes, using 10 sections per condition. **(C)** Rejection rates under the null and scenarios involving directional displacement, changes in expression shape and doubled transcript abundance, compared with a true dispersion change. **(D)** Realized false discovery rate and true-positive rate under Benjamini–Hochberg correction at *q* = 0.05, using 10 sections per condition. Dashed horizontal lines indicate the nominal 5% level where applicable; error bars show simulation uncertainty.

**Figure S3:**
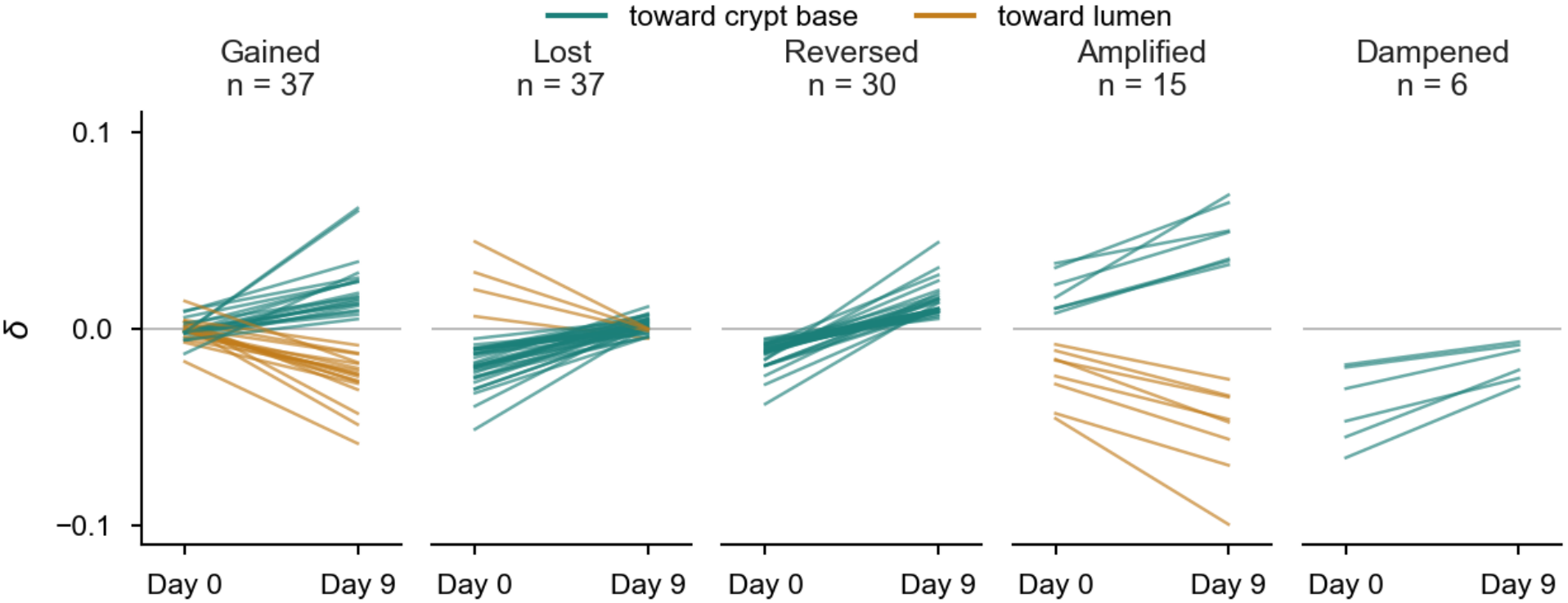
Endpoint classes of the significant displacement changes in DSS colitis. One line per classified significant comparison (125 of the 126), from the pooled *δ* at Day 0 to that at Day 9, colored by the sign of Δ*δ*. An endpoint is positioned when its 95% confidence interval excludes zero. Gained, positioned at Day 9 only; lost, at Day 0 only; reversed, at both with opposite signs; amplified and dampened, at both with the same sign and a larger or smaller magnitude at Day 9. The remaining comparison, *Timp2* in Fibro 6 → IAF 2 (Δ*δ* = +0.014, *q* = 0.041), is not drawn: neither of its endpoints is positioned, so it falls in none of the five classes.

## Notes

### Competing Interest Statement

The authors have declared no competing interest.

